# Intravitreal AAV-Mediated Gene Supplementation in a Mouse Model of KCNV2-Associated Retinopathy

**DOI:** 10.64898/2026.12.22.776102

**Authors:** Nermina Xhaferri, Sumit Biswas, Moritz Lindner

## Abstract

KCNV2-associated retinopathy, a hereditary cone-rod dystrophy, arises from loss of functional K_v_8.2 channel subunits, disrupting retinal physiology and eventually compromising photoreceptor survival. The electrophysiological phenotype of the patients is pathognomonic, with decreased and delayed scotopic responses at low stimulus intensities followed by a fast progression of b-wave amplitudes towards higher stimulus energies, with generally decreased cone responses. The monogenic nature of KCNV2-associated retinopathy and its relatively slow progression make it an attractive candidate for gene supplementation, with a potentially broad therapeutic window. Moreover, the characteristic electroretinographic phenotype provides a robust and rapid functional readout of treatment efficacy. Hence, we have investigated the therapeutic potential of intravitreal AAV-mediated *KCNV2* gene supplementation in the Kcnv2^E151X/E151X^ mouse model, carrying a nonsense mutation orthologous to the common human disease-causing E143X variant. Using the engineered AAV2.GL capsid with enhanced photoreceptor tropism, in combination with the photoreceptor-targeting hGRK1 promoter, we evaluated the effects of different vector doses on retinal function and photoreceptor survival over an eight-month post-treatment period. Gene supplementation resulted in significant improvement in cone and rod function two months after treatment and sustained structural preservation of cone photoreceptors. Although the initial functional improvements were not sustained over time, the transgenic K_v_8.2 remained detectable and co-localized with its physiological partner Kᵥ2.1 even at 8 months following treatment. Together, these findings support the feasibility of intravitreal gene supplementation as a promising approach to treat KCNV2-associated retinopathy.

## Introduction

KCNV2-associated retinopathy, historically termed cone dystrophy with supernormal rod responses (CDSRR), is a hereditary cone-rod dystrophy caused by pathogenic variants in the *KCNV2* gene commonly observed to follow an autosomal-recessive mode of inheritance. [1–3] The *KCNV2* gene encodes the electrically silent potassium channel subunit Kᵥ8.2, which forms heterotetramers with members of the Kᵥ2 family. [4–6] In a healthy retina, Kᵥ2-Kᵥ8.2 complexes are localized in the inner segments of the photoreceptors and contribute to shaping photoreceptor responses to light signals through I_K,x_, a voltage-dependent potassium current that counteracts depolarization driven by the inward dark current. [6] The incorporation of the Kᵥ8.2 subunit modifies channel properties, including voltage-dependent activation, inactivation kinetics, recovery from inactivation and potassium-current magnitudes. [5, 7] At the molecular level, *KCNV2* mutations may either lead to the formation of heteromeric channels with defective potassium conductance or impair heteromerization with Kᵥ2 subunits, favouring the formation of Kᵥ2 homomeric channels. [7] Homomeric Kᵥ2 channels have electrophysiological properties distinct from the heteromers, leading to altered potassium currents and consequently impaired photoreceptor signalling. Regardless of the specific mechanism, I_k,x_ is impaired, resulting particularly in cone loss early in the disease course, while rods are structurally preserved for a long time. In the clinical context, visual symptoms include reduced visual acuity, photophobia, impaired colour vision, variable night blindness, and sometimes nystagmus. [3, 8] Functionally, KCNV2-associated retinopathy displays a distinctive electroretinogram (ERG) response pattern, characterized by generally reduced scotopic a-wave amplitudes and attenuated, delayed b-wave responses to dim light stimuli. With increasing stimulus energy, b-wave amplitudes rise disproportionately, sometimes exceeding normal values. In contrast, photopic responses remain reduced and delayed, reflecting pronounced cone dysfunction. Additionally, reduced oscillatory potentials (OPs) have also been observed. [3, 8–11] KCNV2-associated retinopathy has long been considered a very rare disease. However, a recent population genetic study suggests that KCNV2-associated retinopathy may be more common than previously thought. By analysing the frequencies of disease-linked *KCNV2* variants in large-scale genomic databases, the authors estimated a global prevalence of approximately 1 in 343,926. [12]

Currently, no approved treatment is available to stop or slow the progression of the disease. The monogenic and loss-of-function nature of KCNV2-associated retinopathy makes gene supplementation a promising therapeutic approach, as restoring Kᵥ8.2 expression may enable the formation of functional Kᵥ2-Kᵥ8.2 heteromers and improve photoreceptor function. Moreover, the relatively slow progression of photoreceptor degeneration suggests a large therapeutic window during which restoring intact Kᵥ8.2 expression in the preserved photoreceptors could improve retinal function and limit further degeneration. AAV-mediated delivery of functional *KCNV2* therefore represents a potential strategy to address the underlying molecular defect. Moreover, the availability of mouse models, including one resembling a common human disease-causing mutation (the *Kcnv2^E151X^* mouse model, corresponding to the human E143X variant [13]) along with ERG as a functional readout for treatment success, provides a valuable platform for evaluating the therapeutic efficacy of gene supplementation in vivo.

The present study aims to evaluate the therapeutic efficacy of intravitreal *KCNV2* supplementation in the *Kcnv2^E151X^* mouse model using an engineered AAV2 capsid, with particular emphasis on longitudinal evaluation of retinal function and photoreceptor structural preservation. Unlike mouse models with a complete gene deletion, [14, 15] the present approach may reflect more closely the genetic context of patients carrying a pathogenic *KCNV2* variant, where mutant transcripts or truncated proteins may still be present. This is particularly of relevance for gene supplementation, as the therapeutic transgene must restore Kᵥ8.2 function in the presence of the endogenous mutant allele. Overall, our findings demonstrate the potential of intravitreal *KCNV2* supplementation therapy to improve retinal function and photoreceptor structural preservation, providing further preclinical evidence for gene therapy as a promising strategy to treat KCNV2-associated retinopathy.

## Materials & Methods

### Animals

All the experimental procedures were approved by the Giessen Regional Council Animal Health Authority (Approval File No: TV G 59/2024) and were performed in accordance with the ARVO Statement for the Use of Animals in Ophthalmic and Vision Research. Mutant mice carrying the E151X mutation in Kcnv2, were used [13]. Mice were maintained on a C57BL/6J genetic background under standard housing conditions, with regulated temperature, unrestricted access to food and water and a 12 h light-dark cycle.

### Cell culture

Chinese hamster ovary (CHO) dhFR^−^ cells were maintained as previously described [16] In brief, cells were kept in MEM Alpha Medium supplemented with 10% fetal calf serum (FCS) and 1% penicillin/streptomycin (Invitrogen GmbH, Darmstadt, Germany) in a humidified atmosphere at 5% CO_2_ and 37 °C. Cells were transiently transfected with jetPEI transfection reagent (Polyplus Transfection, Illkirch, France).

### Whole-cell patch-clamp recordings

Whole-cell patch-clamp recordings were performed at room temperature on CHO cells, using an EPC10 USB amplifier and the PatchMaster acquisition software (HEKA Elektronik GmbH, Lambrecht, Germany) as described in [16]. Cells expressing the constructs of interest were identified by GFP expression from an IRES-GFP cassette and visualized using a BX51WI fixed-stage upright microscope (Olympus Corporation, Tokyo, Japan). Patch electrodes were pulled from filamented borosilicate glass capillaries (GB100TF-8P, Science Products GmbH, Hofheim am Taunus, Germany) and had a resistance of 2-4 MΩ when filled with an intracellular solution composed of 135 mM KCl, 3.5 mM MgCl₂, 0.1 mM free CaCl₂, 5 mM EGTA, 5 mM HEPES, and 2.5 mM Na₂-ATP with pH adjusted to 7.3 and osmolarity adjusted to 295 ± 5 mOsm/kg. The extracellular solution contained 144 mM NaCl, 5.8 mM KCl, 0.9 mM MgCl₂, 1.3 mM CaCl₂, 0.7 mM NaH₂PO₄, 5.6 mM D-glucose and 10 mM HEPES, pH 7.4, osmolarity 305 ± 10 mOsm/kg. After formation of a giga-ohm seal, the whole-cell configuration was established and membrane capacitance and series resistance were compensated and monitored during the recordings. Currents were recorded in voltage-clamp mode in response to depolarizing voltage steps ranging from −60 to +40 mV with 10 mV increments from a holding potential of −60 mV. Whole-cell currents were low-pass filtered at 2 kHz (Bessel). Current amplitudes were normalized to whole-cell capacitance and expressed as current density (pA/pF). Inactivation kinetics were assessed by the ratio of the current at the end of the voltage step to the maximal current (I_end_/I).

### Viral vector

The viral vector consisted of an engineered AAV2.GL capsid carrying a human *KCNV2* coding sequence encoding Myc-tagged Kᵥ8.2 (KCNV2-myc; NM_133497.4) [17] under the control of the photoreceptor-specific hGRK1 promoter [18–20], followed by WPRE3, a shorter version of the woodchuck hepatitis virus post-transcriptional regulatory element containing only part of its gamma and alpha subunits [21]. The resulting vector, is hereafter referred to as AAV2.GL-KCNV2. AAV was prepared by a commercial partner (VectorBuilder Inc., Chicago, IL, USA). Viral vectors were injected at three doses, namely high, intermediate and low, corresponding to 1.84 × 10^10^ GC (high dose, HD), 6.13 × 10^9^ GC (intermediate dose, ID) and 2.04 × 10^9^ GC (low dose, LD) per eye, respectively. Dilutions were prepared in sterile PBS supplemented with 0.001% Pluronic F-68 and the control eyes received an equivalent volume of Pluronic F-68-supplemented PBS.

### Intravitreal Injections

Intravitreal injections were performed under a surgical microscope using a custom head support. Viral solutions were diluted to the required concentration, transferred to low-binding tubes, and kept on ice until use. *Kcnv2^E151X/E151X^* mice, aged 4-5 weeks, were anesthetized with isoflurane, placed under the microscope, and the pupils were dilated with tropicamide and phenylephrine as described in [13]. Approximately 1 µL of viral suspension was administered using a Hamilton syringe (World Precision Instruments, Inc., Sarasota, FL, USA) fitted with a 36-gauge NanoFil needle (World Precision Instruments, Inc., Sarasota, FL, USA). Mice were allocated into three treatment cohorts receiving intravitreal injections of AAV2.GL-KCNV2 at LD, ID, or HD, respectively. A fourth cohort of *Kcnv2^E151X/E151X^* mice received PBS and served as the injection control. Animals were subsequently assessed at predefined post-treatment time points using electroretinography and histological analyses.

### Electroretinogram recordings

Full-field electroretinogram recordings were acquired as previously reported [13] following in-house standards described in [22]. Recordings were performed at three time points: 2, 5 and 8 months after administering the AAV vector to assess retinal function over time. ERG data from one eye per animal were included in the analysis, generally from the left eye, unless there was a reason during the injection procedure to suspect that the AAV injection had been unsuccessful, in which case data from the right eye were used. Scotopic ERG responses were assessed after dark adaptation using a stimulus protocol involving flash stimuli ranging from −3 to 0.5 log_10_ cd × s/m².

### Tissue collection and immunohistochemistry

Following enucleation, eyes were subjected to one of two fixation protocols optimized for different antibodies. Right eyes were fixed with 4% paraformaldehyde (PFA, ThermoFisher Scientific Waltham, MA, USA) in phosphate-buffered saline (PBS) for 24 hours, whereas contralateral eyes were fixed for 30 minutes in PFA. Both fixation protocols, tissue processing and immunohistochemistry were performed as previously described in [13]. Briefly, eyes were fixed, cryoprotected, embedded in optimal cutting temperature compound (OCT, Sakura Finetek, Torrance, CA, USA) and sectioned at 20 µm. Cryosections were permeabilized and blocked before incubation with primary antibodies, followed by the corresponding fluorescently labelled secondary antibodies. All antibody details are listed in Table 1. Finally, samples were counterstained with DAPI and mounted using ProLong Gold antifade mounting medium (Thermo Fisher Scientific, Waltham, MA, USA).

**Table 1.** List of primary and secondary antibodies used in this study.

| **Target** | **Host** | **Source** | **Dilution** |
|---|---|---|---|
| **Primary** |  |  |  |
| K<sub>v</sub>8.2 | Mouse | Antibodies Incorporated Cat# 75-435, RRID: AB_2651161 | 1:2000 |
| Myc | Rabbit | Cell Signaling Technology Cat# 2278, RRID: AB_490778 | 1:400 |
| K<sub>v</sub>2.1 | Rabbit | Alomone Cat# APC-012, RRID: AB_2040162 | 1:800 |
| GFAP | Rabbit | Abcam Cat# ab7260, RRID: AB_305808 | 1:1500 |
| Cone Arrestin | Rabbit | Millipore Cat# AB15282, RRID: AB_1163387 | 1:1000 |
| **Secondary** |  |  |  |
| Rabbit | Donkey | Invitrogen Alexa Fluor 488 Cat#A-21202 RRID: AB_141607 | 1:1000 |
| Rabbit | Donkey | Invitrogen Alexa Fluor 568 Cat#A-21206 RRID: AB_2535792 | 1:1000 |
| Mouse | Donkey | Invitrogen Alexa Fluor 488 Cat#A-10037 RRID: AB_11180865 | 1:1000 |

For quantitative analyses, GFAP fibril length was measured along continuous labelled segments from the ganglion cell layer to their distal ends using the segmented line tool in ImageJ. Photoreceptor preservation was quantified by counting the number of rows of DAPI-stained nuclei in the outer nuclear layer (ONL), and cone survival was assessed by quantifying cone arrestin (CArr)-positive somata per field of view (FoV) as reported previously [13].

### Proximity Ligation Assay

Kᵥ2.1-Kᵥ8.2 interactions in retinal tissue from injected mice were assessed using the Duolink® in situ Proximity Ligation Assay (PLA; Sigma-Aldrich, Merck KGaA, Darmstadt, Germany) according to the manufacturer’s instructions. Retinal cryosections were permeabilized in PBS containing 0.2% Triton X-100 for 20 min at room temperature. The sections were subsequently incubated with Duolink® Blocking Solution for 1 h at room temperature in a pre-heated humidified chamber to minimize non-specific antibody binding. Primary antibodies against Kᵥ2.1 and Kᵥ8.2, raised in different host species, were diluted in Duolink® Antibody Diluent at the optimized concentrations (see Table 1) and applied overnight at 4 °C. The following day, sections were washed twice with Wash Buffer A and incubated with the corresponding oligonucleotide-conjugated Duolink® PLUS and MINUS PLA probes (1:5) for 1 h at 37 °C. After washing off the probe solution, the ligation mixture was applied for 30 min at 37 °C with ligase diluted at 1:40. Rolling-circle amplification was subsequently carried out for 100 min at 37 °C using polymerase diluted at 1:80. In the same step, DAPI was included at a dilution of 1:5000 for nuclear counterstaining. All steps following amplification were performed protected from light. Sections were washed twice with 1× Wash Buffer B, followed by a brief wash in 0.01× Wash Buffer B, and mounted using ProLong™ Gold Antifade Mountant. Slides were cured for 24 h at room temperature in the dark before imaging. Fluorescent PLA signals were visualized using a confocal microscope, with discrete fluorescent puncta indicating close molecular proximity between Kᵥ2.1 and Kᵥ8.2.

### Imaging and data analysis

Stained retinal cryosections were imaged as described [13] using a Zeiss LSM 710 confocal microscope (Zeiss, Oberkochen, Germany) with identical acquisition settings for comparative analyses. Image processing and quantification were performed in ImageJ (NIH, Bethesda, MD) [23]. Photoreceptor survival after treatment was statistically assessed using pairwise permutation tests against the PBS group with Holm correction. Oscillatory potential amplitudes were analysed using a two-way mixed ANOVA. Post-hoc comparisons between each treatment group and PBS controls were performed using Dunnett’s multiple-comparison procedure, applied separately to each OP component. For the in vitro electrophysiological data, current density and inactivation were analysed using MANOVA with Pillai’s trace, followed by pairwise comparisons of the supplemented group with the Kᵥ2.1 + Kᵥ8.2 and Kᵥ2.1 + Kᵥ8.2-AAA groups, with Holm correction for multiple testing. Generative AI (GTP 6.2, OpenAI, CA, USA) was used for proofreading.

## Results

### 3.1 Müller glial activation starts at 3.5 weeks in *Kcnv2^E151X/E151X^* mice

The optimal time point for intervention with gene supplementation therapy would be before the onset of neuronal damage. Glial fibrillary acidic protein (GFAP) upregulation in Müller glial cells is one of the earliest indicators of neuronal damage [24, 25]. We hence sought to determine the precise onset of GFAP upregulation and thereby set the time of intervention for our study. In our recently published paper [13], we reported that GFAP expression was already increased in 4-week-old *Kcnv2^E151X/E151X^* mice. Therefore, we first analysed retinal cryosections from young wild-type *Kcnv2^WT/WT^* and homozygous *Kcnv2^E151X/E151X^* mice at ages ranging from 1 week to 3.5 weeks (Figure 1). We immunostained for GFAP and measured the length of GFAP fibrils extending towards the outer retina. We saw no clear differences in fibril lengths between *Kcnv2^WT/WT^* and *Kcnv2^E151X/E151X^* mice aged up to 3 weeks, with values remaining at or near the zero baseline. At 3.5 weeks, *Kcnv2^E151X/E151X^* mice showed increased GFAP fibril length (25.0 µm, n = 2; mean) compared with *Kcnv2^WT/WT^* mice (4.67 ± 2.40 µm, n = 3), suggesting that retinal loss starts as early as this age (Figure 1B).

**Figure 1.**
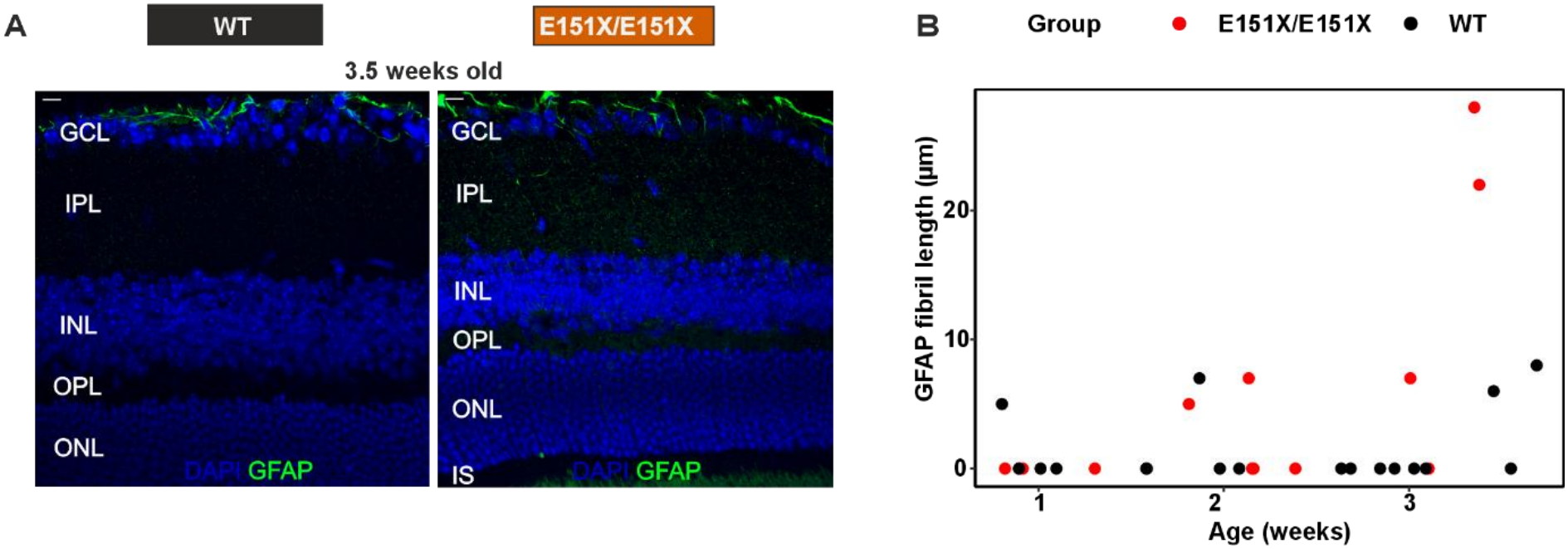
Müller glial activation in young Kcnv2^E151X/E151X^ mice. (A) Representative retinal sections from 3.5–week–old Kcnv2^WT/WT^ and Kcnv2^E151X/E151X^ mice stained for glial fibrillary acidic protein (GFAP). GFAP immunoreactivity shows that in 3.5-week-old mutant mice, fibrils have already started to extend towards the outer retina. In age-matched Kcnv2^WT/WT^ mice, staining shows no detectable glial activation. (B) Quantification of GFAP fibril length in Kcnv2^WT/WT^ (black dots) and Kcnv2^E151X/E151X^ (red dots) mice aged 1 to 3.5 weeks. Up to 3 weeks, mice show comparable values of GFAP fibril length. Mutant mice approximately half a week older showed increased GFAP fibril length, indicative of Müller glial activation, whereas in Kcnv2^WT/WT^ mice of the same age, values remained at baseline. Each dot represents one biological sample.

### 3.2 Confirmation of KCNV2-myc transgene expression after intravitreal delivery

Based on these observations, we reasoned that therapeutic intervention should ideally occur before or shortly after the onset of reactive gliosis. In a human patient, this would be a stage where the affected individual still perceives relatively little visual impairment. Hence, an intravitreal treatment approach would be preferable compared with a subretinal approach associated with higher surgical risks. We therefore used the engineered AAV2.GL capsid that has proven excellent photoreceptor tropism upon intravitreal delivery [17] together with a rod- and cone-specific hGRK1 promoter [18–20] to drive expression of Myc-tagged human Kᵥ8.2. In addition, we reasoned that transgenic Kᵥ8.2 expression levels should ideally match the expression levels of native Kᵥ8.2 under healthy conditions, as physiologically there is a fraction of homomeric Kᵥ2 channels [5] that should not be forced into Kᵥ8.2-Kᵥ2 heteromers by excessive Kᵥ8.2 expression. We therefore included a shorter version of the woodchuck hepatitis virus post-transcriptional regulatory element, WPRE3, which displays approximately 83.4% of the transgene expression achieved by the original WPRE [21]. The resulting AAV2.GL-KCNV2 was intravitreally injected into eyes of mice at the age of 4-5 weeks, mimicking a short time lag from theoretical disease onset to treatment onset in a patient. One cohort of mice was intravitreally injected with PBS as a control. To confirm successful long-term retinal transduction following intravitreal delivery, transgene expression was assessed by immunohistochemistry 8 months after injection of 2.04 × 10^9^ GC of AAV2.GL-KCNV2 (or PBS). Indeed, widespread Myc immunoreactivity could be observed (Figure 2A, top), whereas no specific signal was observed in any of the mice treated with PBS (Figure 2A, bottom). In the AAV2.GL-KCNV2-treated mice, Myc signal was predominantly seen in the inner segments of the photoreceptors, indicating successful transduction of the target cells and transgene product targeting to the desired subcellular compartment. We next assessed whether the transgenic Kᵥ8.2 was spatially co-localized with its interaction partner, Kᵥ2.1, using a proximity ligation assay (PLA). PLA fluorescent puncta were observed specifically in the photoreceptor layer of the AAV2.GL-KCNV2-treated mice, whereas no PLA signal was detected in the control sample (Figure 2C). The spatial distribution of PLA signals was predominantly restricted to the inner segment compartment, consistent with the physiological subcellular localization of Kᵥ8.2/Kᵥ2.1 heteromers. This observation supports close spatial association between AAV-delivered Kᵥ8.2 and its interaction partner Kᵥ2.1. Altogether, these data provide evidence of long-term transgene expression following a single administration, with Kᵥ8.2 remaining detectable across substantial retinal regions and appropriately associated with Kᵥ2.1 up to at least 8 months post-treatment.

**Figure 2.**
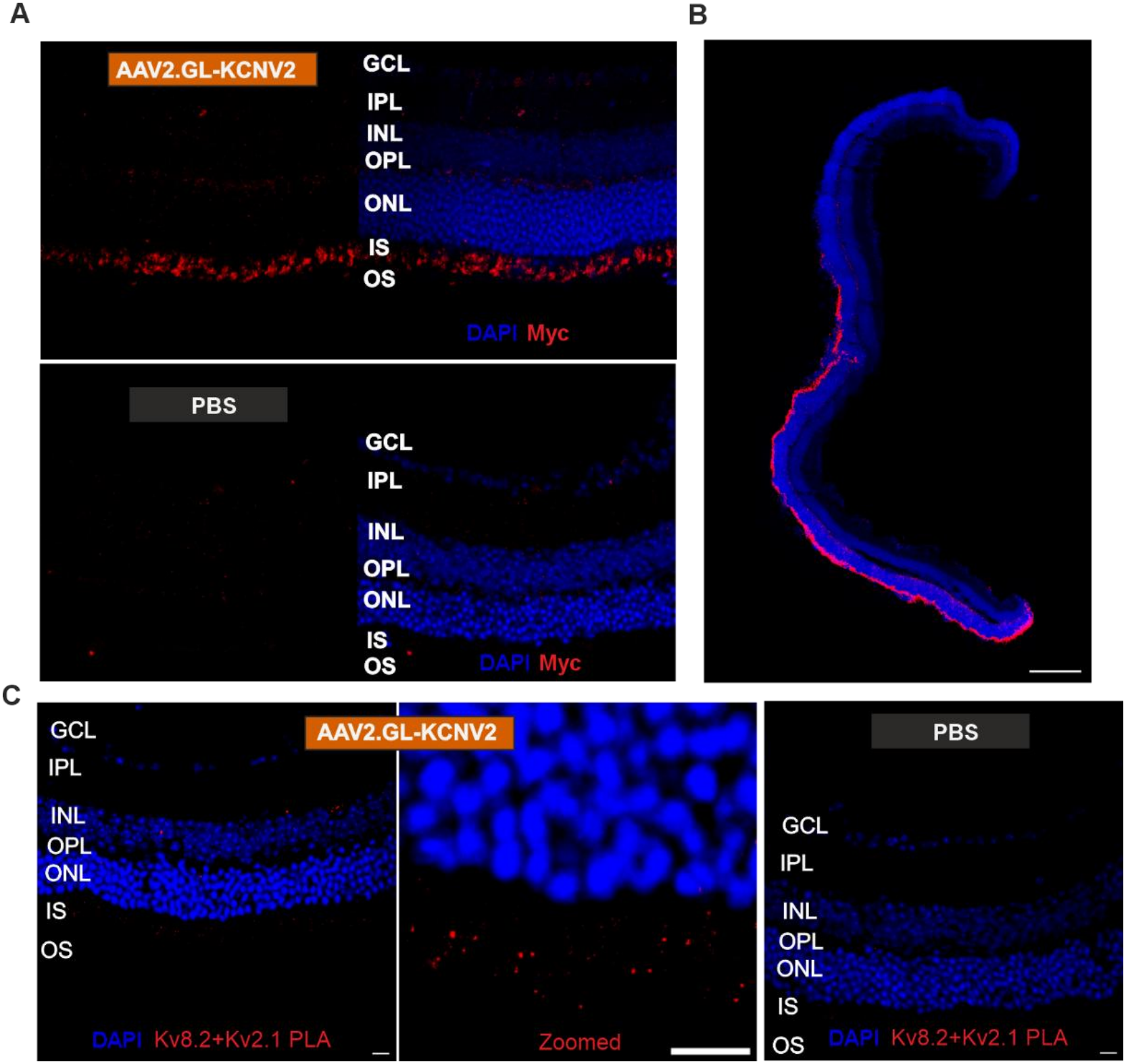
Retinal expression of virally delivered Myc-tagged Kᵥ8.2 following intravitreal KCNV2 supplementation. (A) Representative immunohistochemistry images of retinal cryosections from AAV2.GL-KCNV2-treated (top) and PBS-injected (bottom) Kcnv2^E151X/E151X^ mice, showing Myc-tagged Kᵥ8.2 expression. (B) Representative whole-retina image illustrating Myc-tagged Kᵥ8.2 expression 8 months after administration. (C) Representative images of in situ proximity ligation assay (PLA) showing the close proximity of Kᵥ8.2 and Kᵥ2.1 in retinal cryosections of treated mice; treated, left and middle (magnified); PBS-injected, right. Nuclei were counterstained with DAPI (blue). Scale bars: 10 µm (A), 300 µm (B), and 10 µm (C).

### 3.3 Scotopic responses

To examine whether AAV-mediated expression of Kᵥ8.2 in photoreceptors could rescue function in *Kcnv2^E151X/E151X^* mice, we performed longitudinal ERG assessments in mice either injected with PBS as a control or AAV2.GL-KCNV2 at three different doses (2.04 × 10^9^ GC: low dose, LD; 6.13 × 10^9^ GC: intermediate dose, ID; 1.84 × 10^10^ GC: high dose, HD) at 2, 5, and 8 months post-injection. Scotopic ERG responses, originating exclusively from rods, were assessed across a wide range of dim stimuli (Figure 3). At 2 months post-treatment, a-wave amplitudes, directly reflecting photoreceptor activity, were significantly increased in all three treatment groups (HD, ID, LD) compared to PBS controls, across all stimulus strengths, starting from −2 log_10_cd × s/m^2^, where the a-wave normally becomes detectable (Figure 3B). For b-wave amplitudes, we similarly observed higher amplitudes across all tested intensities. Notably, KCNV2-associated retinopathy is usually characterized by a faster progression of the scotopic b-wave. Hence, treatment would be expected to increase b-wave amplitudes at the low stimulus energies more than at higher stimulus energies. We could partially observe such an effect, but only when disregarding the responses to the dimmest stimulus (Figure 3C). The b-wave implicit times, which are prolonged in KCNV2-associated retinopathy across stimulus energies, did not show any difference between treated and control mice for any stimulus energy (Figure 3D). Longitudinal assessment of scotopic ERGs revealed that the improvement in a-wave amplitudes did not persist at 5 or 8 months after treatment (Figure 3E). Similarly, b-wave amplitudes and implicit times did not differ between cohorts at these later time points (data not shown).

**Figure 3.**
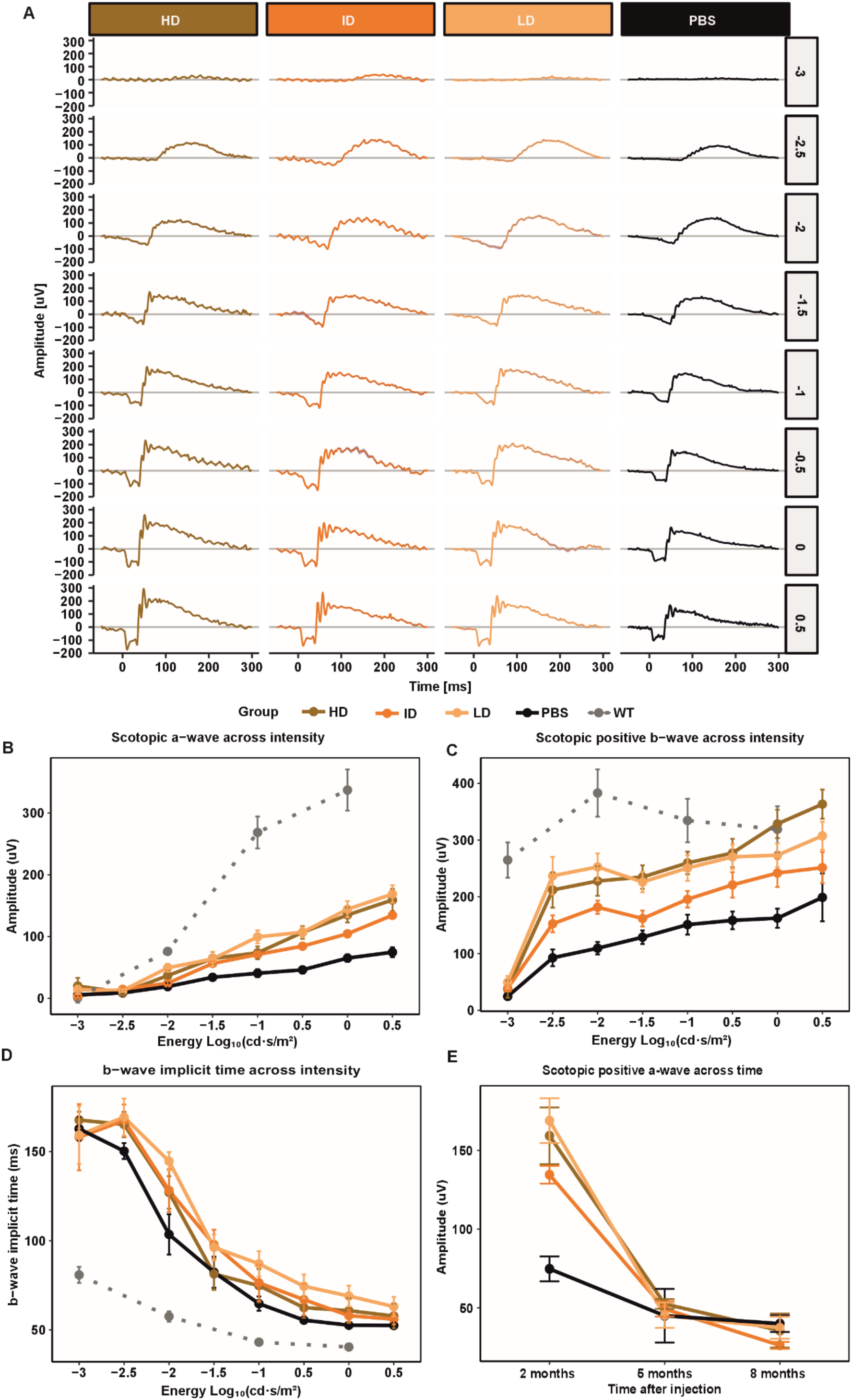
Scotopic ERG responses in Kcnv2^E151X/E151X^ mice injected with HD, LD, ID or PBS. (A) Representative ERG traces for each group in response to increasing flash energies (−3 to 0.5 log_10_cd × s/m²). Dark-adapted positive a-wave (B) and b-wave (C) amplitudes across increasing energies at 2 months post-injection. (D) b-wave implicit times as a function of stimulus energy. (E) Scotopic positive a-waves over time. Data from Kcnv2^WT/WT^ mice for B-D were obtained from an independent, previously conducted analogous experiment and are shown for reference only [13]. Data for B-E are shown as mean ± SEM.

### 3.4 Photopic responses

Next, we analysed the effect of *KCNV2* gene supplementation on the photopic ERG responses (Figure 4). In agreement with the human phenotype, light-adapted ERG responses originating from cone photoreceptors are strongly reduced in *Kcnv2^E151X/E151X^* mice. Following *KCNV2* gene supplementation, the cone response was significantly increased compared to the control mice two months post-treatment. The amplitudes of the a-waves were significantly higher in all three treatment groups and all three stimulus intensities (Figure 4B). With respect to the b-waves, the groups treated with the high and low doses of the transgene-carrying vector showed significant increases in amplitudes across all intensities, compared with the group that was injected with PBS (Figure 4C). For mice that received the intermediate dose, b-wave amplitudes were also higher than in the control group across all intensities, but statistical significance was reached only at 1 log_10_ cd × s/m^2^. As with the dark-adapted responses, a- and b-wave amplitudes did not differ between controls and treated mice at either 5 or 8 months post-injection (Figure 4D & E).

**Figure 4.**
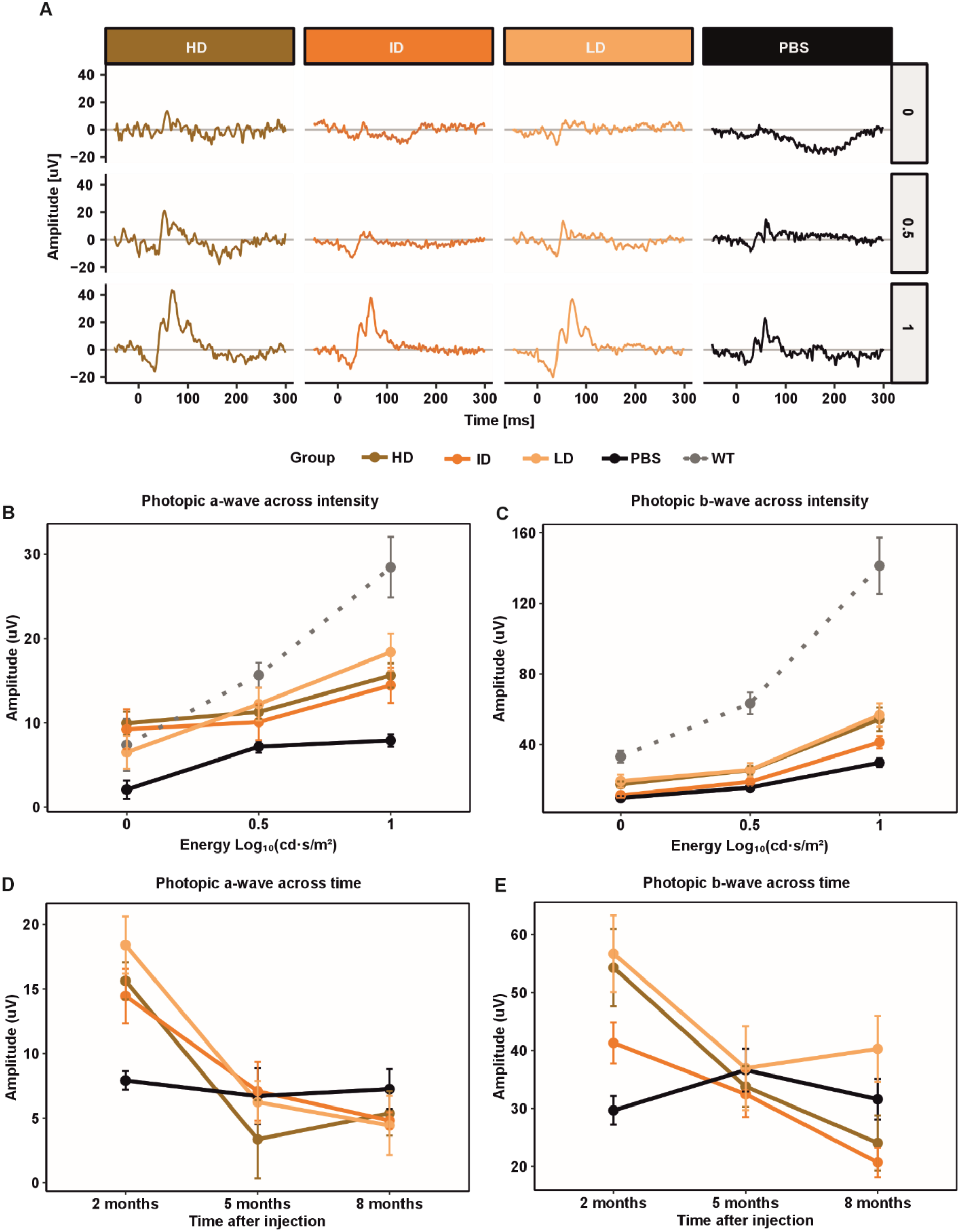
Photopic ERG responses in Kcnv2^E151X/E151X^ mice injected with HD, LD, ID or PBS. (A) Representative photopic ERG traces for each group in response to increasing flash energies (0, 0.5, and 1 log_10_ cd × s/m²). Amplitudes of the positive a-wave (B) and b-wave (C), recorded under light-adapted conditions, reflecting cone photoreceptor and bipolar cell activity, respectively, at 0, 0.5, and 1 log_10_ cd × s/m², at 2 months post-injection. (D) Photopic positive a-wave and (E) b-wave as a function of time after administration of the virus. (B-C) Data from Kcnv2^WT/WT^ mice from an independent experiment are included for visual reference [13]. Data for B-E are shown as mean ± SEM.

### 3.5 Oscillatory potentials

Oscillatory potentials (OPs) were further analysed to evaluate changes in inner retinal responses following treatment (Figure 5). Representative traces showed the characteristic OP1, OP2, and OP3 components across all four groups (Figure 5A). Quantification of OP amplitudes revealed higher mean OP amplitudes in the treated groups compared with PBS controls, with HD showing significantly higher values across all three wavelets (OP1-OP3) (Figure 5B). Together, these findings indicate that *KCNV2* supplementation was associated with changes in amplitudes of the oscillatory potential response. As with a- and b-wave amplitudes, OP improvement did not persist beyond 2 months post-treatment.

**Figure 5.**
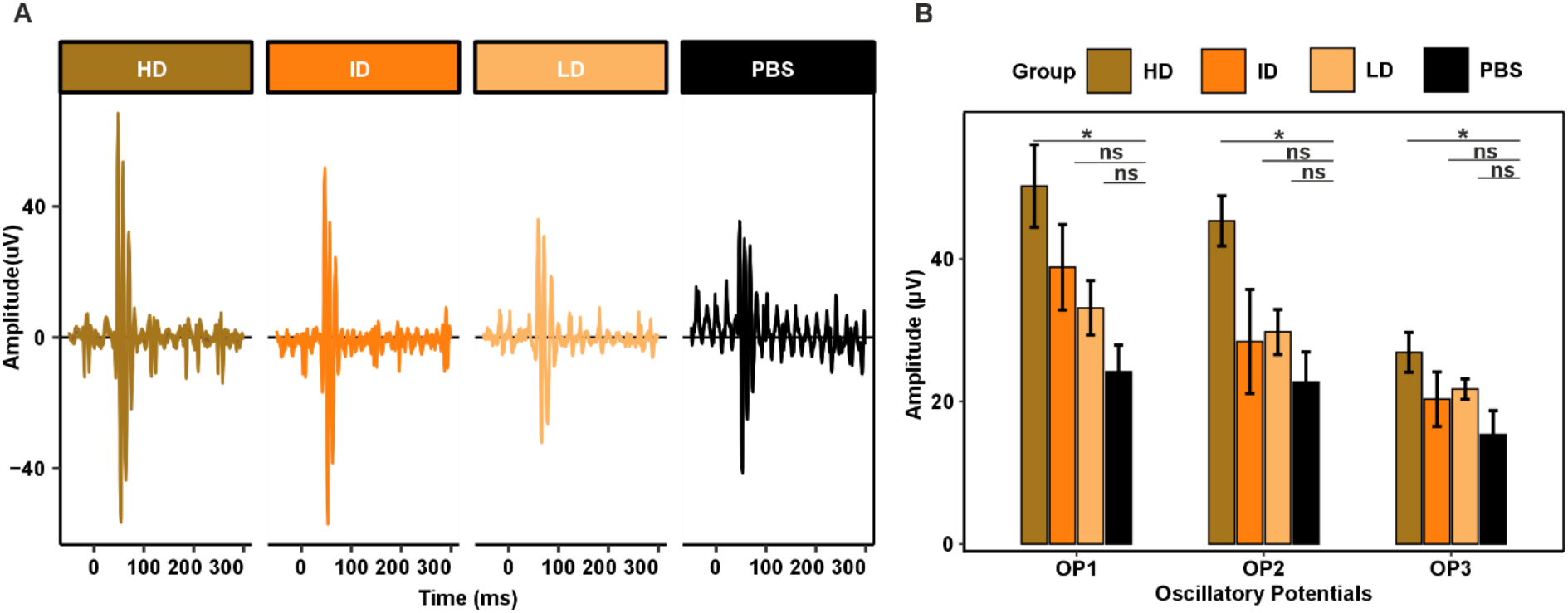
Oscillatory potentials in Kcnv2^E151X/E151X^ mice injected with HD, LD, ID or PBS. (A) Representative oscillatory waveforms recorded from mice treated with HD, LD, ID or PBS. (B) Quantitative comparison of OP1, OP2, and OP3 amplitudes across the four groups at −1 log_10_ cd × s/m², 2 months after vector administration. Data are presented as mean ± SEM.

### 3.6 Photoreceptor survival after treatment

Finally, we investigated whether the treatment affected the structural preservation of photoreceptors, which normally degenerate gradually over the course of the disease. For this purpose, retinal samples collected 8 months after treatment were assessed for overall photoreceptor as well as cone survival. Eight months post-treatment, i.e., at roughly 9 months of age, treated mice tended to have more photoreceptor rows than the PBS-injected controls (Figure 6A). However, the overall difference did not reach statistical significance (Figure 6B). With regard to cone counts, a higher number of cone arrestin-immunopositive somata was observed across all treatment groups compared with PBS controls. This trend could be observed in all three dose groups but only reached statistical significance in the LD group.

**Figure 6.**
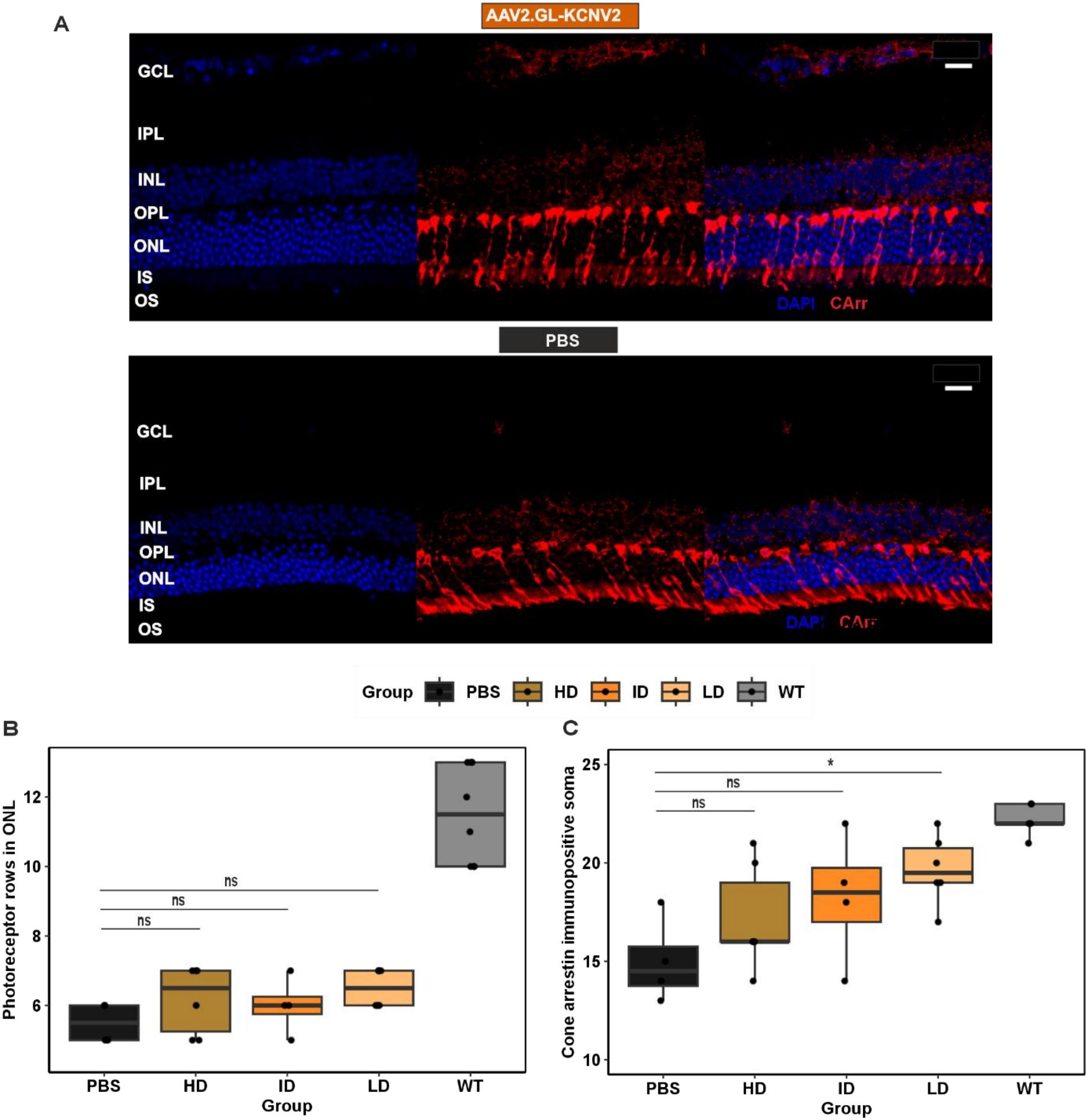
Photoreceptor survival in Kcnv2^E151X/E151X^ mice after KCNV2 gene supplementation. (A) Representative immunohistochemical images of retinal cryosections from mice treated with 2.04 × 109 GC (LD) AAV2.GL-KCNV2 (top) and PBS-injected mice (bottom) stained with cone arrestin and counterstained with DAPI illustrating cone and overall photoreceptor survival, respectively. Quantitative summary of mean number of photoreceptor rows in the ONL (B) indicating photoreceptor survival and cone arrestin-immunopositive somata indicating cone survival (C) in all groups (HD, ID, LD, PBS) at 8 months post-injection. Data from Kcnv2^WT/WT^ mice from independent experiments are included for visual reference [13]. Boxplots indicate the median and interquartile range. (n = 4–6). Statistical analyses were performed using pairwise permutation tests against the PBS group, with Holm correction for multiple testing.

### 3.7 In vitro functional rescue of an alternative *KCNV2* variant

Pathogenic mutations are reported in distinct functional domains of the Kᵥ8.2 protein [26]. The single most common mutation E143X, which corresponds to the mutation in the mouse line used here, leads to early truncation in the NAB domain, likely preventing heteromerization and thus favouring the formation of Kᵥ2 homomers. Yet other common mutations reside in the pore domain of Kᵥ8.2 [2, 8, 27] and such mutations could exhibit a dominant-negative effect with formation of non-conducting Kᵥ2-Kᵥ8.2 heterotetramers. In other words, heterotetramers would assemble but would be unable to conduct potassium ions because of a defective pore. To test if a gene supplementation therapy could still restore function under such conditions, we sought to model a *KCNV2* gene supplementation therapy in vitro using patch-clamp electrophysiology. We first compared Kᵥ2.1 expressed alone with Kᵥ2.1 co-expressed with wild-type (WT) Kᵥ8.2 to confirm the electrophysiological properties of Kᵥ2.1-Kᵥ8.2 heterotetramers in CHO cells (Figure 7). Kᵥ2.1 expressed alone generated currents with high current densities (1276.6 pA/pF) and rapid inactivation kinetics (residual current at the end of a 10 s voltage step to 20 mV = 25 % of peak current). Co-expression of Kᵥ2.1 with wild-type Kᵥ8.2 resulted in the expected lower current densities (189.1 pA/pF) and slower inactivation (residual current: 32%). We next assessed the effect of the →GYG-to-AAA substitution in the Kᵥ8.2 pore motif. Co-expression of Kᵥ2.1 with the Kᵥ8.2-AAA produced a current with inactivation kinetics resembling those of Kᵥ2.1 expressed alone, but lower current densities (579.8 pA/pF; residual current: 22%). Notably, current densities under these conditions were in fact higher than upon Kᵥ2.1-Kᵥ8.2 co-expression, possibly because of increased formation of functional Kᵥ2.1 homotetramers alongside non-conducting Kᵥ2.1-Kᵥ8.2-AAA heterotetramers.

**Figure 7.**
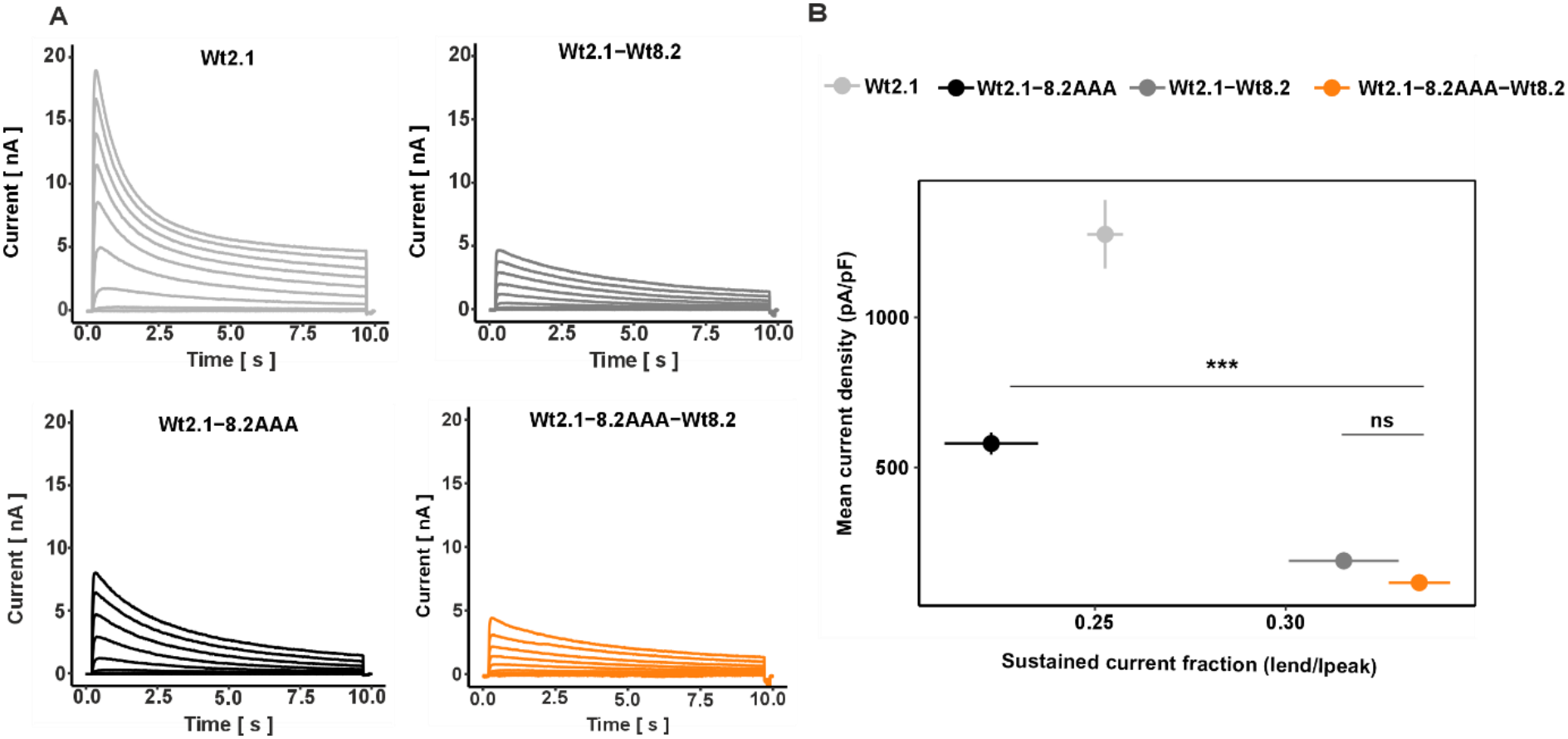
In vitro modelling of functional rescue by KCNV2 supplementation using whole-cell patch-clamp recordings in CHO cells. (A) Representative current traces for each experimental condition: Kᵥ2.1 alone (light grey), Kᵥ2.1 + Kᵥ8.2 (dark grey), Kᵥ2.1 + Kᵥ8.2-AAA (black) and Kᵥ2.1 + Kᵥ8.2-AAA + Kᵥ8.2 (orange). (B) Summary plot showing mean current density of each condition and sustained current fraction, calculated as the current at the end of the voltage pulse relative to the peak current. Both parameters were measured at 20 mV. Data are presented as mean ± SEM with n = 5–7 cells per group.

Finally, to model *KCNV2* gene supplementation in vitro, we co-expressed Kᵥ2.1 and Kᵥ8.2-AAA with an excess of WT Kᵥ8.2. Supplementation restored the lower current density (116.3 pA/pF) and slower inactivation (34%) characteristic of Kᵥ2.1-Kᵥ8.2 heterotetramers (Figure 7B). Pairwise multivariate comparisons showed a significant difference between the supplemented and Kᵥ2.1-Kᵥ8.2-AAA groups (p = 1.40 × 10⁻⁶), whereas no significant difference was detected between the supplemented and Kᵥ2.1-Kᵥ8.2 groups (p = 0.139).

## Discussion

In the present study, we investigated the therapeutic potential of *KCNV2* gene supplementation therapy in a mouse model carrying the orthologue of a common human disease-causing variant. Our findings demonstrate that intravitreal administration of the photoreceptor-targeting engineered capsid AAV2.GL, carrying the KCNV2-myc transgene under the hGRK1 promoter, can successfully restore Kᵥ8.2 expression in retinal photoreceptors. Myc-tagged Kᵥ8.2 remained detectable and in close spatial association with its physiological partner Kᵥ2.1 long after treatment, and supplementation resulted in improved retinal function. Interestingly, despite persistent transgene expression and evidence of photoreceptor preservation at eight months after treatment, the initial functional benefits were only detectable at the earliest time point. Furthermore, in vitro electrophysiological experiments suggest that *KCNV2* supplementation may also be applicable to variants that retain the ability to form heteromeric channels but impair their function.

### Peculiarities of silent-channel subunit gene supplementation

A peculiarity in *KCNV2* gene supplementation arises from the nature of Kᵥ8.2 as an electrically silent α-subunit. It cannot form functional channels on its own and relies on heterotetramerization with other Kᵥ family members, specifically Kᵥ2 in photoreceptors. [4, 5, 28, 29] The electrophysiological properties of these heteromers differ substantially from those of the respective Kᵥ2 homomers. In murine photoreceptors, Kᵥ8.2 interacts with Kᵥ2.1 in rod and cone inner segments, while in primates it additionally assembles with Kᵥ2.2 in cone inner segments. These heteromers contribute to Iₖₓ, the outward potassium current counterbalancing the inward dark current in resting photoreceptors [6, 30]. Compared with Kᵥ2.1 homomers, Kᵥ2.1-Kᵥ8.2 heteromers activate at more hyperpolarised potentials, exhibit lower current densities and show less pronounced inactivation. Consequently, the absence of Kᵥ8.2 or early truncating mutations result in increased formation of Kᵥ2 homomers, setting the dark potential of photoreceptors to higher values and attenuating temporal filtering. Interestingly, data reported by Gayet-Primo and colleagues suggest that distinct populations of homomeric Kᵥ2 and heteromeric Kᵥ2-Kᵥ8.2 channels coexist in healthy photoreceptors [6]. Thus, successful *KCNV2* gene supplementation may require not only the restoration of heteromeric channel function but also the re-establishment of a physiological balance between homomeric and heteromeric channels, rendering the level of Myc-tagged Kᵥ8.2 expression a potentially critical determinant of therapeutic efficacy.

### Transient functional recovery despite persistent structural rescue

*KCNV2* supplementation resulted in an initial improvement in cone-mediated retinal responses and a partial improvement of the rod phenotype. While a-wave amplitudes increased across a broad range of stimulus energies, the characteristic accelerated progression of the scotopic b-wave towards higher stimulus energies and the delayed b-wave peaks were not fully corrected. Thus, while supplementation improved photoreceptor responses, it did not entirely restore the physiological properties of signal transmission in the rod pathway. Notably, the increase in scotopic a-wave amplitudes was accompanied by an increase in oscillatory potential amplitudes. It has been suggested that decreased OP amplitudes in KCNV2-associated retinopathy arise from inner retinal K^+^ imbalance [14]. As our observations showed that the increases in scotopic a-wave and oscillatory potential amplitudes were similar in magnitude, we conclude that there is no evidence that the achieved rescue of I_K,x_ in photoreceptors alone could be insufficient to restore intraretinal K^+^ homeostasis, which would be a requirement for persistent visual function recovery.

Neither the improvement in scotopic nor that in photopic responses, however, was sustained throughout the observation period. This is particularly interesting given that Kᵥ8.2 expression and its spatial association with Kᵥ2.1 were still detectable eight months after treatment using PLA. Preferential loss of transduced photoreceptors or a decrease in transgene expression over time could account for these observations. Yet, both these possibilities appear unlikely. If a decrease in transgene expression was the reason, then some dose dependence in the ERG recordings at early time points would be expected. Likewise, if loss of transduced photoreceptors (be it for excessive or insufficient transgene expression) was causative, some dose dependence should have been seen in the histological photoreceptor and cone counts. Still, it might be possible that all tested vector doses or the levels of transgene expression achieved by the cis-regulatory elements employed were too high and dose dependence was not observed due to ceiling effects and hence excessive I_K,x_ or disproportion between Kᵥ2 homomers and Kᵥ2-Kᵥ8.2 heteromers [6], only enabled transient functional recovery. On the other hand, the transduction rates observed here appeared very high at eight months and it seems unlikely that this would have been the case if a relevant selective loss of transduced cells had happened before. Future studies should aim to establish the minimum effective vector dose and, ideally, relate the extent of functional rescue to the abundance of Kᵥ8.2 relative to its interaction partners. Mechanistically, alterations in retinal metabolism have recently been reported in Kᵥ8.2-deficient mice [31]. It is thus conceivable that partial or inaccurate restoration of I_K,x_ might suffice to alleviate some of the chronic cellular stress associated with Kᵥ8.2 deficiency impeding durable functional recovery.

When interpreting the extent of structural preservation, it also needs to be taken into consideration that rod loss in murine models of KCNV2-associated retinopathy appears to exceed that observed in humans, where the rod-dominated peripheral retina remains largely intact even in advanced disease stages (discussed in [13]). Potential reasons for this discrepancy may include species-specific differences in the structural basis of I_K,x_, with only primate cones expressing Kᵥ2.2, or differences in the cellular environment of cone photoreceptors [6]. In this regard, Inamdar and colleagues observed degeneration of cones following loss of Kᵥ8.2 in a cone-dominated mouse retina, whereas cone numbers remained largely unaffected in their conventional *Kcnv2* knockout mouse [14]. One potential explanation for the increased susceptibility of human foveal cones might therefore be the lack of immediately surrounding rod photoreceptors providing trophic and metabolic support, for instance through the rod-derived cone viability factor (RdCVF) [32]. Consequently, it remains to be established which findings in the mouse models showing mixed rod and cone degeneration are directly translatable to humans and where cone-dominated or cone-only mouse models should be used to more closely mimic the human phenotype.

### Applicability of gene supplementation across distinct pathogenic *KCNV2* variants

Our in vitro electrophysiological findings provide insight into the potential of Kᵥ8.2 supplementation to restore heteromeric channel function, including in the presence of pore-defective variants. Unlike subunits with early truncating mutations, which are unable to participate in heteromer formation, subunits with pore-affecting mutations would usually assemble into heterotetramers but form non-conducting channels due to a defective pore. This has also been shown to be the case for *KCNV2* pore mutations [7], which result in the formation of non-conducting Kᵥ2.1-Kᵥ8.2 heteromers, potentially sequestering Kᵥ2.1 subunits that would otherwise be available for the formation of functional channels [7]. Upon co-expression of Kᵥ2.1 with the Kᵥ8.2 pore mutant, we observed substantially larger current densities than upon co-expression with wild-type Kᵥ8.2, with inactivation kinetics closely resembling those of homomeric Kᵥ2.1 channels. This suggests that, despite the formation of non-conducting heteromers, a considerable fraction of Kᵥ2.1 subunits remains available for the formation of homomeric channels.

Additional expression of wild-type Kᵥ8.2 fully restores the normal electrophysiological phenotype observed upon Kᵥ2.1 + wild-type Kᵥ8.2 co-expression. This suggests that the presence of pore-mutant Kᵥ8.2 does not prevent functional wild-type Kᵥ8.2 from associating with Kᵥ2.1, indicating that gene supplementation therapy could also be suitable for patients with mutations in the Kᵥ8.2 pore. One possible explanation for this observation may be that the wild-type Kᵥ8.2 subunits recruit Kᵥ2.1 subunits that would otherwise assemble into homomeric channels. This finding is also in line with the observation that KCNV2-associated retinopathy follows an autosomal recessive mode of inheritance even in the case of pore-affecting mutations ([33], i.e., the presence of pore-defective Kᵥ8.2 subunits does not preclude the formation of functional heteromeric channels in heterozygous individuals).

### Converging findings and implications for clinical translation

Recently, Rashwan et al. also attempted AAV-mediated gene supplementation for KCNV2-associated retinopathy using subretinal delivery. [34] Consistent with our findings, in their study, restoration of Kᵥ8.2 expression resulted in significant functional improvement, although complete ERG normalization was not achieved. In both studies, under scotopic conditions a normalization of a-wave amplitudes as well as b-wave amplitudes could be observed. Nevertheless, the abnormally accelerated progression of the b-wave amplitude, a hallmark of the human disease phenotype suggested as a biomarker for therapeutic efficacy [35], overall persisted.

While Rashwan et al. employed subretinal vector administration, the present study explored intravitreal delivery as a less invasive alternative. Given the relatively slow progression of KCNV2-associated retinopathy, therapeutic intervention may take place at a stage when substantial retinal integrity and residual visual function are still preserved. Under these circumstances, avoiding the additional mechanical stress associated with retinal detachment during subretinal administration would be particularly desirable. Intravitreal administration is also less technically demanding and can be performed without general anaesthesia [17]. A notable finding of Rashwan et al. was the functional improvement observed following therapeutic intervention at six months of age, which was restricted to the rod system, while no recovery in cone function (being the more relevant aspect in human disease) was observed. This suggests that the treatment window may indeed be restricted to early disease stages, highlighting the need for intravitreal or other less invasive treatment options.

In agreement with our results, functional rescue was not sustained across all response types in the study by Rashwan et al. While we already observed a loss in functional improvement in scotopic and photopic responses at 6 months of age (5 months after treatment), Rashwan et al. observed a functional improvement even at 15 months post-treatment, which is encouraging. Yet, this improvement was restricted to the rod system, and cone responses showed no lasting improvement. Together, this highlights the challenges associated with achieving sustained functional rescue that need to be addressed.

While the results of both studies are not directly comparable because they involved different ERG protocols, different disease models and treatment strategies, taken together, they point towards similar challenges that need to be addressed: timing of intervention, vector dose and durability of functional rescue in order to pave the way towards translation.

### Limitations

Several limitations of the present study should be considered when interpreting the findings described herein. Importantly, transgene expression was assessed only at the experimental endpoint, preventing conclusions about its extent at earlier stages. It is therefore possible that a larger population of photoreceptors initially expressed the therapeutic transgene and contributed to the early functional improvements, but that some of these cells were subsequently lost as retinal degeneration progressed.

Furthermore, the relationship between transgene expression, photoreceptor survival, and retinal function could not be directly established at the individual-eye level. In addition, different fixation protocols were required for the assessment of cone survival and transgene expression, meaning that these measurements were performed in different eyes. Consequently, transgene expression could not always be correlated with functional outcomes, and it was therefore not possible to determine whether the preserved cones were also expressing the therapeutic transgene. Future studies assessing transgene expression at multiple time points, together with functional measurements and photoreceptor survival in corresponding eyes, could help clarify the reasons behind the limited durability of functional rescue.

Further limitations of the present study include the absence of a vector-only control group which would allow potential vector-related effects to be distinguished from transgene-specific effects, as well as visually guided behavioural assessments that would provide insight into whether electrophysiological improvements translate into improved visual performance.

## Conclusion

Altogether, the successful expression of the transgene, the significant restoration of the retinal response and the higher preservation of cones and rods in the treated mice support intravitreal gene supplementation as a promising strategy to treat KCNV2-associated retinopathy, while emphasizing the importance of optimizing the timing to achieve better and sustained therapeutic effects. However, the discrepancy between the greater structural preservation of photoreceptors and the apparent loss of functional improvement over time needs to be addressed in future studies.

